# In vivo Assessment of Stomatal Structure and Function Coupled with Cell Specific Hyperspectral Reflectance

**DOI:** 10.64898/2026.12.21.775765

**Authors:** Yuxin Cheng, Xinguang Zhu, Yizhou Wang, Yan Liang, Yin Wang, Jiayang Xie, Haiyan Cen

## Abstract

Stomatal dynamics govern leaf CO_2_ uptake and water loss, yet real-time in vivo measurements are limited by their small size, rapid responses, and the difficulty of capturing dynamics without disturbing the leaf microenvironment. Here we develop a photosynthesis-hyperspectral microscopic imaging (P-HMI) system, which integrates cell-resolved imaging and hyperspectral reflectance with gas-exchange measurements while repeatedly tracking the same stomatal regions from a custom-designed leaf chamber. Based on the system, single-cell spectral variation patterns and structural change trends of stomata were revealed under different environments and across species. In maize, pore area closely tracked chamber-level stomatal conductance. Longitudinal analysis showed that stomatal opening covaried with changes in subsidiary-cell projected area, whereas no detectable association was found with guard-cell projected area. Guard-cell spectra nevertheless provided the highest predictive performance among the tested models for pore area and stomatal conductance. Across the tested species, stomatal opening was accompanied by a recurring blue-region response near 456 nm. These findings extend stomatal phenotyping beyond morphology, with cell-specific reflectance providing complementary information about stomatal and photosynthetic function.

**Significance Statement:** Stomata regulate carbon dioxide uptake and water loss, shaping plant productivity and water use efficiency. However, conventional stomatal phenotyping focuses largely on structural traits, leaving the physiological information encoded in cellular reflectance largely unexplored. Here, we developed an approach that simultaneously monitors stomatal structure, cell-specific reflectance, and leaf gas exchange in vivo. We identified shared spectral responses to stomatal opening across diverse species and demonstrated the predictive value of cellular spectra for stomatal structure and function. This approach extends stomatal phenotyping beyond morphology by linking cell-resolved spectral information with leaf-level physiological responses.

## Introduction

Stomata are microscopic pore structures on the leaf epidermis that regulate CO_2_ update for photosynthesis and water vapor loss through transpiration. Stomatal conductance to water vapour (*g*_*sw*_) determines the rate of gas exchange, directly linking net CO_2_ assimilation rate (*A*) to water use efficiency, and serving as a critical determinant of plant productivity and stress tolerance (1). Understanding how stomal structure and function change over time is essential for characterizing plant responses to environmental variation and identifying traits relevant to crop improvement (2–4).

Extensive studies of static stomatal traits, such as density and size, have advanced our understanding of stomatal developmental genetics, plant water-use strategies, and terrestrial carbon-water fluxes (4–7). However, static structural traits provide limited insight into the dynamic changes in stomatal aperture under varying environmental conditions, highlighting the need for time-resolved measurements of stomatal dynamics (8–11). Gas exchange measurements quantify stomatal conductance at the leaf level but do not directly capture the behavior of individual stomata (12). Conversely, microscopic imaging resolves stomatal morphology and aperture but is often performed separately from physiological measurements, resulting in difficulty to resolve the dynamic coupling between stomatal structure and function, particularly under fluctuating environmental conditions or localized stress (13–19). Methods that simultaneously capture stomal morphology and physiological activity are therefore needed to address this gap (20).

Moreover, stomatal movements are governed by intricate intra- and intercellular processes that involve physicochemical phenomena such as water transport and sugar metabolism (21). However, direct measurements of their biochemical characteristics remain challenging due to the minimal size and specific allocation of stomata. Leaf reflectance spectra have been used to estimate biochemical and physiological traits in wheat (22). Hyperspectral microscopic imaging (HMI) extends spectral analysis to the microscopic scale and has been investigated to predict traits such as soluble solids content from the reflectance spectra of fruit cross-sections (23). In hyperspectral images of cereal grains, surface curvature altered reflectance intensity by changing optical path lengths and illumination across the sample (24). Similar effects may complicate the interpretation of cell-specific reflectance spectra from the uneven epidermis of intact leaves.

Here, we present a novel photosynthesis-hyperspectral microscopic imaging (P-HMI) system that simultaneously captures stomatal structure, spectra, and gas exchange. The system enables repeated observations of the same stomatal regions while monitoring leaf gas exchange. Using maize, we examined the relationships between stomatal pore area and conductance, characterized changes in guard cell (GC) and subsidiary cell (SC) projected area during stomatal movement, and evaluated the potential of cell-specific spectral information to predict stomatal structure and functional traits. We further examined spectral responses associated with stomatal opening across multiple species. This approach provides a means to characterize stomatal dynamics through coordinated structural, spectral, and physiological measurements at cellular resolution across diverse species.

## Results

### Development and validation of P-HMI for simultaneous cell-resolved stomatal imaging and leaf gas exchange measurements

The P-HMI system enables in vivo hyperspectral imaging synchronized with real-time gas exchange measurements (Fig. 1a, b). It centers on a custom-designed, airtight leaf chamber in which a latex membrane seals the microscope objective, enabling flexible positioning of the imaging field without compromising chamber airtightness (Fig. 1c). Connected to a portable photosynthesis system, the chamber regulates the internal microenvironment and simultaneously measures *g*_*sw*_ and *A*. A 6 cm^2^ clamp secures the leaf centrally, with gas leakage below 1% of the total gas flow. A miniaturized fan mounted on the vertical chamber wall was used to reduce boundary layer resistance (25). Leaf temperature is monitored via a sensor probe in direct contact with the leaf surface upon clamping, while a transparent film above the measurement zone transmits external illumination.

**Figure 1.**
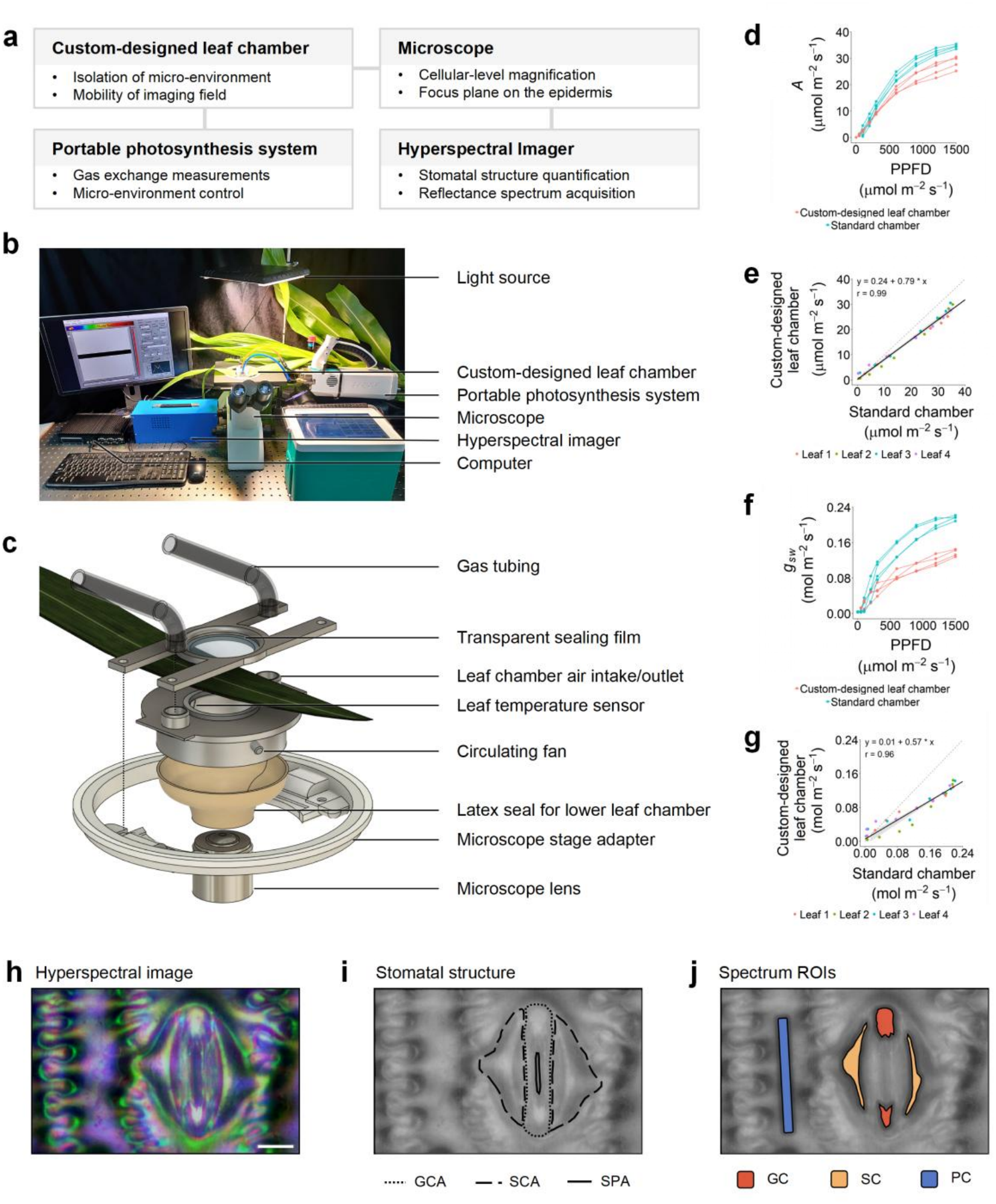
Synchronized acquisition of stomatal structure, spectrum and gas exchange using photosynthesis-hyperspectral microscopic imaging (P-HMI) system. **a**, Functions of the components in the P-HMI system. **b**, Schematic of the P-HMI system. **c**, Design of the customized leaf chamber. **d**, Comparison of leaf carbon assimilation rates (*A*) measured across a range of photosynthetic photon flux densities (PPFDs) using the custom-designed leaf chamber and a commercial leaf chamber connected to the same portable photosynthesis system. Data represent four biologically independent samples. **e**, Relationship between *A* measurements obtained using the custom-designed and commercial leaf chambers. The solid line indicates the Deming regression fit, the shaded area denotes the 95% confidence interval, the dashed line indicates the 1:1 relationship, and r denotes Pearson’s correlation coefficient calculated from paired chamber measurements. **f and g**, Same as d and e, respectively, but for stomatal conductance (*g*_*sw*_). **h**, Hyperspectral imagery of maize stomata. **i**, Stomatal structure measurements of guard cell area (GCA), subsidiary cell area (SCA) and stomatal pore area (SPA). **j**, Regions of interest (ROIs) labeled for spectrum extractions of guard cell (GC), subsidiary cell (SC) and pavement cell (PC). Scale bars, 5 μm.

Performance evaluation of the custom-designed leaf chamber against a commercial leaf chamber across a light-response experiment shows that *A* and *g*_*sw*_ measurements were strongly correlated (r = 0.99 and 0.96, respectively; Fig. 1d–g). Deming regression revealed systematic proportional differences, with slopes of 0.79 for *A* and 0.57 for *g*_*sw*_. These differences probably reflect the abaxial-only measurement geometry of the custom chamber, compared with the two-sided measurement of the commercial chamber, as well as biases associated with different light-source spectra and irradiance calibration. We therefore used the untransformed custom-chamber measurements for downstream spectral modelling, while noting the resulting models are internally consistent but will require chamber-specific calibration before transfer to other configurations.

The optical path of the microscope was coupled to a visible and near-infrared hyperspectral imager to acquire stomatal spectral images (Fig. 1h), from which guard cell area (GCA), subsidiary cell area (SCA) and stomatal pore area (SPA) were quantified, and single-cell spectra of GCs, SCs and pavement cells (PCs) were extracted (Fig. 1i, j). We then assessed how focal plane affects stomatal spectra (*SI Appendix*, Fig. S1). Imaging the same stoma at four focal planes (one in focus, three out of focus) yielded distinct spectra from identical GC and SC regions (*SI Appendix*, Fig. S1a, b). In particular, peaks and valleys in the visible spectral region were significantly amplified in out-of-focus images acquired on the internal side of the epidermis (*SI Appendix*, Fig. S1c, d). In contrast, PCs showed consistent spectra across focal planes (*SI Appendix*, Fig. S1e), likely due to their greater transverse thickness, which keeps all focal planes within the cell interior. We observed that all cell types exhibited typical leaf spectra features with low reflectance at 665-675 nm due to chlorophyll absorption, followed by pronounced red edge effects. Because most epidermal cells lack chloroplasts, these features were likely influenced by chlorophyll signals from the underlying mesophyll. The corresponding PC spectrum served as a local background reference and was subtracted from all GC and SC spectra used in subsequent analyses to reduce the mesophyll contribution (*SI Appendix*, Fig. S1f,g). We next examined planar spectral variation across an approximately 1 cm^2^ epidermal region. Notably, variation among stomata within this region exceeded that among plants, revealing substantial microscale heterogeneity even among neighboring stomata (*SI Appendix*, Fig. S1h–k).

### Concurrent changes in stomatal structure, cell reflectance spectra, and leaf gas exchange

We then assessed stomatal structure alongside leaf gas exchange under contrasting light and [CO_2_] treatments in the custom-designed chamber. Using grid-based spatial landmarks, we relocated the same individual stomata on each leaf across treatments, enabling repeated *in vivo* measurements over a range of stomatal opening states (Fig. 2a). Two-way analysis of variance (ANOVA) revealed significant effects of both treatment factors on SPA (Fig. 2b; *SI Appendix*, Fig. S2a), which increased from 0 μm^2^ in the dark (fully closed) to a maximum observed opening of 36.41 μm^2^ under high light and low [CO_2_]. For GCA and SCA, treatment effects were not statistically significant, although SCA showed a decreasing trend. Gas-exchange measurements confirmed distinct physiological states across treatments, with higher light and lower [CO_2_] increasing *g*_*sw*_, while *A* was light-limited under low irradiance and CO_2_-limited under low [CO_2_] at higher irradiance (Fig. 2c; *SI Appendix*, Fig. S2b,c).

**Figure 2.**
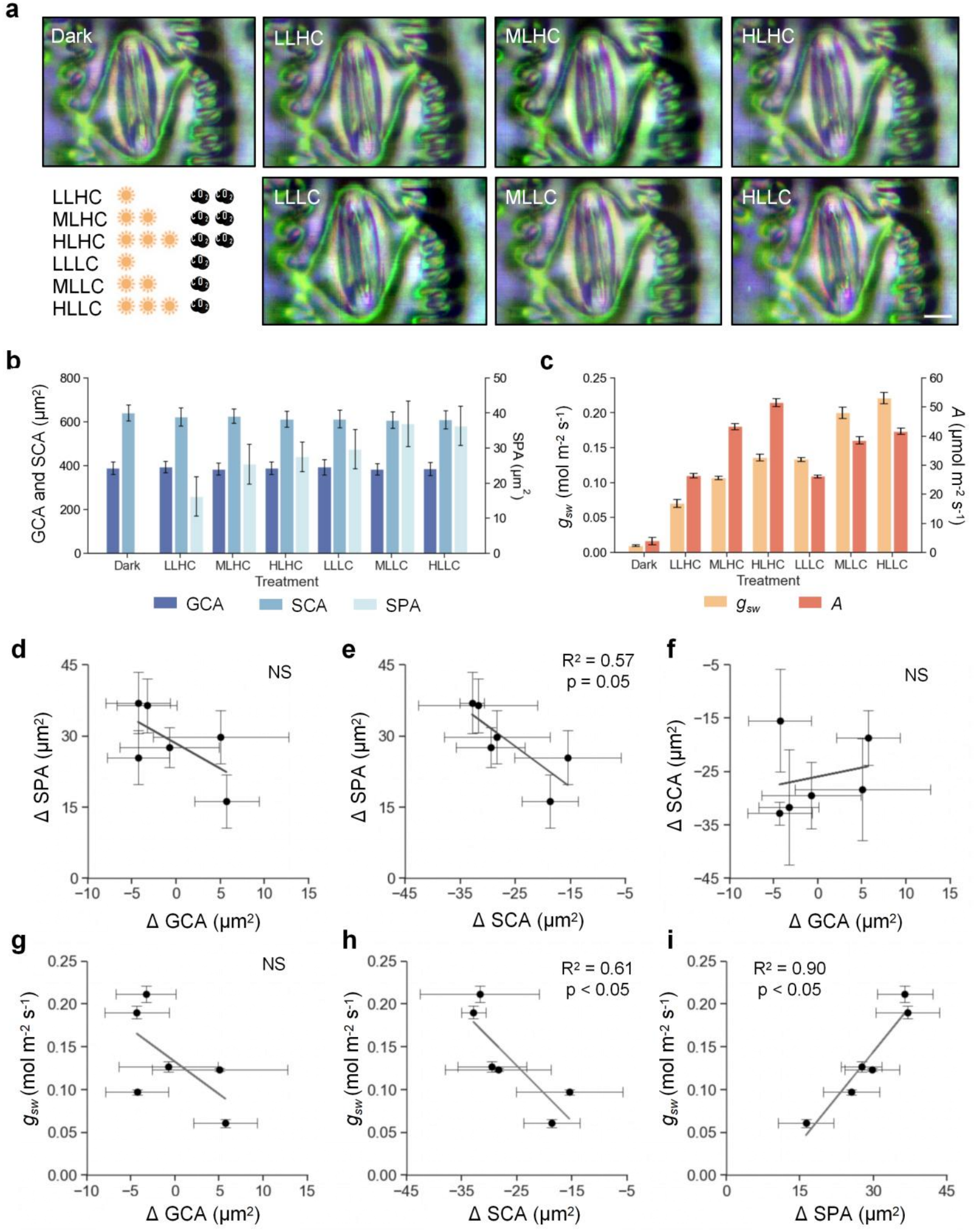
Structural and functional responses of stomata in diverse environments. **a**, Structural dynamics of the same representative stoma in different treatments, as illustrated in pseudo-color images. Treatments include low light with high [CO_2_] (LLHC), medium light with high [CO_2_] (MLHC), high light with high [CO_2_] (HLHC), low light with low [CO_2_] (LLLC), medium light with low [CO_2_] (MLLC), high light with low [CO_2_] (HLLC), and dark. Scale bars, 5 μm. **b**, Measurements of stomatal structure of guard cell area (GCA), subsidiary cell area (SCA), and stomatal pore area (SPA) in each treatment. **c**, Measurements of gas exchange, including stomatal conductance (*g*_*sw*_) and net carbon assimilation (*A*) in each treatment. **d,e,f,g,h,i**, Structural-functional relationships of stomata by using pairwise correlations among ΔGCA, ΔSCA, ΔSPA and *g*_*sw*_. Δ = treatment – dark. Data are presented as means of four biologically independent samples with error bars indicating the standard error. The best-fit lines are shown along with the coefficient of determination (R^2^) and associated P-value. NS represents no significant difference.

Pairwise correlation analysis among structural traits revealed that changes in SPA were significantly negatively correlated with changes in SCA (R^2^ = 0.57, p = 0.05), whereas no significant correlation was detected between changes in SPA and GCA, indicating that subsidiary-cell dynamics could be a stronger determinant of stomatal opening than guard-cell dynamics (Fig. 2d-e; *SI Appendix*, Fig. S3). Regarding the relationship between structural and functional traits, changes in SCA within the imaged region correlated significantly with chamber-level *g*_*sw*_ (R^2^ = 0.61, p < 0.05, Fig. 2h), and a high correlation was observed between *g*_*sw*_ and changes in SPA (R^2^ = 0.90, p < 0.05, Fig. 2i). No significant correlation was found between *g*_*sw*_ and changes in GCA (Fig. 2g). Notably, the positive relationship between *g*_*sw*_ and SPA was highly consistent across all plant replicates (*SI Appendix*, Fig. S4), supporting the central role of dynamic pore adjustments in regulating *g*_*sw*_ (26). Within the present experimental dataset, structural traits exhibited greater variability across plant replicates than functional traits, with coefficients of variation ranging from 12.5% for SCA to 41.4% for SPA. In contrast, *g*_*sw*_ and *A* varied less, with coefficients of 7.7% and 5.3%, respectively.

### Prediction of stomatal pore area and leaf gas exchange from cell reflectance spectra

We next evaluated single-cell spectral variation of stomatal regions under different light and CO_2_ environments. PC spectra, used here as a local background reference, showed broad environment-dependent shifts across the visible and near-infrared regions, with pronounced differences around the blue-green region, green peak, red absorption valley and near-infrared bands (Fig. 3a, d). Band-wise ANOVA indicated that light was the dominant factor shaping PC spectra, affecting multiple continuous visible bands and additional regions near 740-800 nm, whereas CO_2_ effects were more restricted and interaction effects were limited. In contrast, GC and SC spectra showed more localized, cell-specific responses, including a prominent blue-region difference near 460 nm and additional treatment-sensitive regions in the red-edge and near-infrared bands (Fig. 3b,c,e,f). These results demonstrate that light and CO_2_ shape cell-specific spectral responses across distinct candidate spectral regions, providing a basis for identifying spectral fingerprints linked to stomatal structural and physiological responses under changing environments.

**Figure 3.**
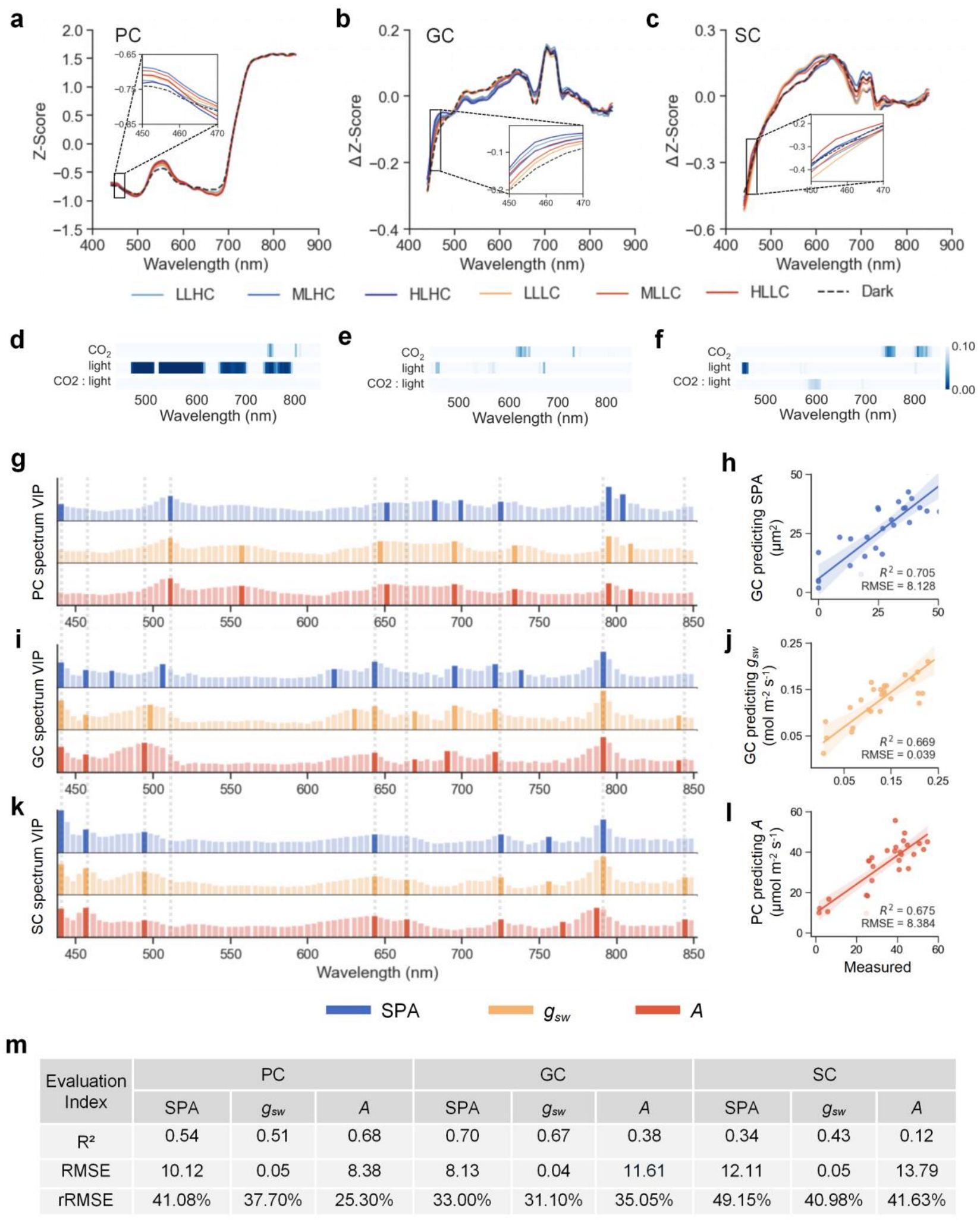
Spectral responses of stomata in each treatment and predictive model establishment. a,b,c, Stomatal spectra of pavement cell (PC), guard cell (GC) and subsidiary cell (SC) in each treatment, including low light with high [CO_2_] (LLHC), medium light with high [CO_2_] (MLHC), high light with high [CO_2_] (HLHC), low light with low [CO_2_] (LLLC), medium light with low [CO_2_] (MLLC), high light with low [CO_2_] (HLLC), and dark. **d,e,f**, Spectral regions showing the effects of [CO_2_], light intensity, and their interaction. The brightness of the heatmap represents the magnitude of the P-value in two-way analysis of variance (ANOVA). **g,i,k**, Variable importance in projection (VIP) scores of stomatal pore area (SPA), stomatal conductance (*g*_*sw*_), and net carbon assimilation (*A*) estimated from PC, GC, and SC spectra. Darker bars indicate VIP scores greater than 1. Vertical dashed line in gray indicates ten selected bands used in partial least-squares regression (PLSR) modeling. **h,j,l**, Scatter plots showing best performed predictive models for SPA, *g*_*sw*_ and *A*, respectively. The best-fit lines are shown for each plot, along with coefficient of determination (R^2^) and root mean square error (RMSE). **m**, Summary of prediction powers using the spectra of different cell types for SPA, *g*_*sw*_ and *A*. The evaluation metrics include R^2^, RMSE, and the relative root mean square error (rRMSE).

We further assessed the predictive capacity of PC, GC, and SC spectra for SPA, *g*_*sw*_, and *A*, respectively, by using a two-step partial least squares regression (PLSR) modeling approach. After variable importance in projection (VIP) evaluation, several wavelengths were consistently identified as informative across all models, whereas others were retained only in specific models (Fig. 3g,i,k). A total of 10 sensitive wavelengths were selected (440, 456, 494, 511, 643, 664, 695, 725, 791, and 844 nm), and were subsequently used to develop PLSR prediction models. Among all prediction tasks, GC spectra exhibited the strongest predictive capability for SPA and *g*_*sw*_, with R^2^ values of 0.70 and 0.67, respectively, indicating GC spectra are more sensitive to neighboring pore structural changes than SC spectra (Fig. 3h,j,m; *SI Appendix*, Fig. S5). Meanwhile, PC spectra achieved the highest predictive ability for *A* (R^2^ = 0.68), likely because they captured chlorophyll-related background signals from underlying mesophyll tissues that are closely associated with photosynthetic activity (Fig. 3l,m; *SI Appendix*, Fig. S5). Although prediction accuracy varied among traits, sensitive spectral bands were generally consistent across cell types. Conversely, certain bands, such as 456 nm and 844 nm, were significant only in GC and SC spectra, suggesting unique spectral signature across stomatal cell types.

### A shared spectral response to stomatal opening at 456 nm across six plant species

To assess whether spectral signatures extended beyond maize, we compared spectra between closed and open stomata across species using the same workflow. The plant species, including maize, wheat, purslane, rice, *arabidopsis*, and tobacco, represent both monocots and dicots, as well as a range of photosynthetic types (C_3_, C_4_ and C_4_-CAM). Stomatal pores were readily visualized in all species except rice, and clear morphological differences were observed between monocots and dicots (Fig. 4; *SI Appendix*, Fig. S6). Although standardized reflectance spectra varied considerably among species, their first derivatives showed a generally conserved response to stomatal opening, with a significant decrease at 456 nm in all species. In rice, however, the conserved spectral feature was detectable only in SCs, and both GCs and SCs showed little spectral response across the measured wavelength range (Fig. 4c). The spectral anomaly observed in rice is likely attributable to the presence of cuticular papillae on the leaf surface, which are composed primarily of cutin and wax, have evolved mainly for water repellence and pathogen defense but also induce strong light scattering, thereby significantly altering the leaf reflectance spectrum (27). This finding in rice highlights the potential influence of cuticular biochemical composition on leaf reflectance across species and genotypes, underscoring the need for further analyses to investigate these interactions in greater detail.

**Figure 4.**
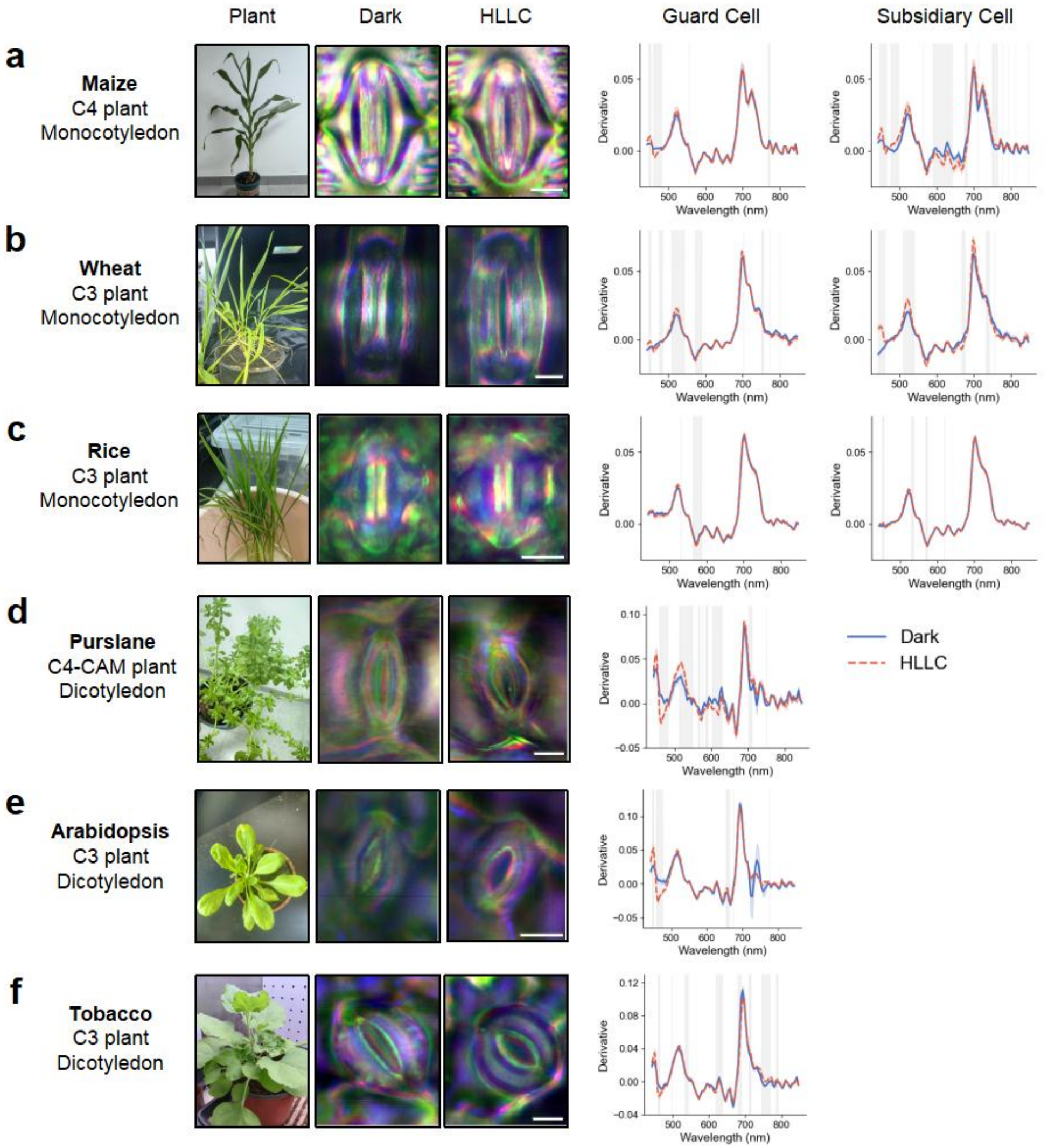
Spectral responses in diverse plant species. Structure and spectrum captured for maize **(a)**, wheat **(b)**, rice **(c)**, purslane **(d), *arabidopsis* (e)**, and tobacco **(f)** under dark and high light with low [CO_2_] (HLLC) treatment. Pseudo-color imagery is used for illustration. The first derivative of spectrum were used to make comparisons across species. The solid blue and dashed red lines represent the first derivatives of standardized reflectance spectra under dark and HLLC conditions, respectively. The gray shadings indicate spectral regions with significant differences between dark and light condition (p<0.05). n = 4 biologically independent samples, mean ± s.e. Scale bars, 5 μm.

## Discussion

In this study, we developed an approach for synchronously and nondestructively monitoring stomatal structure, cell-specific reflectance, and leaf gas exchange in vivo. In maize, changes in subsidiary-cell projected area were associated with stomatal opening, whereas no detectable association was found for guard-cell projected area. Despite these contrasting structural relationships, GC spectra provided the highest predictive performance for SPA and *g*_*sw*_, while PC spectra were more informative for *A*. Furthermore, complementing this structural insight, single-cell spectral analysis reveals a conserved spectral signature near 456 nm that tracks stomatal opening across phylogenetically diverse species differing in stomatal morphology and photosynthetic pathways. These findings demonstrate that cell-specific reflectance provides information complementary to conventional stomatal morphometry, offering opportunities to investigate the relationships between cellular dynamics and leaf physiological function.

Previous studies have established approaches for observing stomatal responses under controlled environmental conditions, including sealed-chamber microscopy (28) and the integration of confocal imaging with leaf gas-exchange measurements (20). Extending these approaches to cell-resolved hyperspectral imaging requires reliable reflectance measurements during repeated observations and sufficient spatial flexibility for sampling multiple stomatal regions. To address these requirements, we integrated coaxial illumination with a microscope objective positioned inside the lower chamber, facilitating spectral measurements under consistent light field. In addition, our design extends the objective lens directly into the lower leaf chamber, eliminating the need for imaging through a glass window, thereby reducing reliance on long-working-distance objectives. A flexible latex membrane surrounding the objective maintained chamber airtightness while permitting lateral movement across a centimeter-scale sampling area (*SI Appendix*, Fig. S1h). This capability is particularly relevant given the substantial spectral variation observed among neighboring stomata within the same leaf region (*SI Appendix*, Fig. S1i-k). Such spatial heterogeneity highlights the importance of sampling multiple stomatal regions when relating cell-specific reflectance to leaf-level gas exchange.

Synchronized assessment of stomatal structural, spectral, and functional traits in maize revealed that SCA decreased significantly as the pore opened. Two factors may explain these patterns. First, in maize, SC walls feature higher pectin content, whereas GC walls are more lignified (29–31). Higher pectin content likely enhances SC flexibility, enabling deformation that drives opening while GCA remains relatively constant. Second, cross-sectional studies show that GCs displace laterally into adjacent SCs during opening (32). The structural dynamics observed in SCs were consistent with a decrease in turgor pressure during stomatal opening, but the area measurements did not reveal the reciprocal GC-SC dynamics expected from classical osmotic and turgor-based models (33, 34), as the correlations between changes in SCA and GCA were not statistically significant (Fig. 2f). Therefore, it will be interesting to explore three-dimensional (3D) volumetric imaging of stomatal dynamics, which could move beyond two-dimensional (2D) projections to elucidate how structure coordination across the complex cell scales with gas-exchange performance and ultimately guide breeding for stomatal traits that enhance water-use efficiency.

The relationships between cellular reflectance and physiological traits revealed an additional dimension of stomatal dynamics. Although changes in GCA were not significantly associated with SPA, GC spectra provided the best prediction of SPA and *g*_*sw*_ among the cell types tested. This suggests that GC reflectance may capture changes in cellular properties that are not resolved by projected area alone. One possible explanation involves osmotic regulation and carbohydrate metabolism during the stomatal movement, in which sucrose and malate contribute to cellular osmotic adjustment (21). Previous studies (35, 36) have associated wavelengths near 732 nm with sucrose and near 454 and 698 nm with malate, which are close to several wavelengths selected by our PLSR models. These spectral correspondences raise the possibility that the observed reflectance changes are partly associated with metabolic processes underlying stomatal movement. However, given the overlapping spectral contributions of cellular constituents and the influence of cell geometry and light scattering, these wavelengths cannot be assigned directly to individual metabolites without further biochemical validation. In contrast to GC spectra, PC spectra provided the best prediction of *A*, potentially reflecting optical contributions from chlorophyll containing mesophyll tissues beneath the epidermis. The contrasting predictive performance among cell types highlights the different sources of physiological information contained in cellular reflectance.

The recurring spectral response near 456 nm across the six species examined suggests that stomatal opening may be accompanied by shared changes in cellular optical properties despite differences in stomatal morphology and photosynthetic pathways. Although this wavelength falls within the blue spectral region involved in light-mediated stomatal regulation, the observed reflectance response should be distinguished from blue-light perception during stomatal opening. Its biochemical mechanism of this spectral response remains to be established. Moreover, the response in rice was detectable only in SCs, potentially reflecting the influence of cuticular papillae on surface light scattering (27). These observations suggest that shared spectral responses associated with stomatal movement can coexist with species-specific optical properties of the epidermis. Further investigations combining cellular spectroscopy with biochemical measurements and controlled manipulation of stomatal aperture would help establish the mechanism and physiological specificity of this blue-region response.

The interpretation of cellular reflectance requires consideration of both the optical sampling plane and contributions from underlying tissues. Our focal-plane analysis revealed substantial spectral variation in GCs and SCs with imaging depth, emphasizing the importance of consistent focal positioning during repeated measurements (*SI Appendix*, Fig. S1a-e). Although the use of adjacent PC spectra as a local background reference reduced the contribution of underlying mesophyll tissues, the corrected spectra may still contain optical signals from surrounding tissues. Furthermore, because light and CO_2_ influence both cellular reflectance and gas exchange, future experiments that independently manipulate stomatal opening and photosynthetic activity would help distinguish stomata-specific spectral responses from broader environmental and physiological effects. Independent validation across genotypes, species, environmental conditions, and chamber configurations will also be important for establishing the generality of the spectral-functional relationships. By extending stomatal phenotyping beyond morphological measurements, P-HMI provides an opportunity to investigate how cellular optical properties change during stomatal movement and how these changes relate to leaf carbon assimilation and water loss.

## Materials and Methods

### Plant materials

Maize (*Zea mays L*.) cv. ZhengDan 958 was used in this study. Three batches of maize seeds were grown in a controlled environment chamber at Zhejiang University in Hangzhou, Zhejiang Province, China (30°17’N, 120°05’E) and sown on November 10, 2023, January 22, 2024, and June 3, 2024, respectively. To investigate the stomatal response under diverse environment treatments, the first two batches of maize were cultivated in a controlled environment chamber, which was set to a photoperiod of 14 hours of light and 10 hours of darkness with the temperature of 28°C and the relative humidity of 60%. The third batch of maize was moved to open-air conditions after germination and was used for diurnal experiments. Plants were grown in pots with the diameter of 29.2 cm in diameter and the height of 26.5 cm, filled with approximately 13 L of nutrient soil and treated with normal fertilization. Young, fully expanded mature leaves at the V7-V9 growth stages were used for measurements. Other plants species, including wheat, purslane, rice, *arabidopsis*, and tobacco, used in our study were obtained from commercial suppliers and grown under similar conditions.

### Custom-designed P-HMI system

Data acquisition was conducted by using a custom-designed P-HMI system, comprising a LI-6800 portable photosynthesis system (Li-Cor, Inc. Lincoln, NE, USA), a visible and near-infrared hyperspectral imager (HIS-RSVNIR-1392, Isuzu Optics, Taiwan, China), and custom-designed leaf chamber. Microscopic imaging was performed using an inverted coaxial optical microscope (NE900, Ningbo Yongxin Optics, Zhejiang, China) equipped with a halogen lamp. The optical path of the microscope was coupled to a visible and near-infrared region hyperspectral imager, which operated as an internal push-broom scanner, allowing both camera and sample to remain stationary during image acquisition. The main body of the custom-designed leaf chamber as the key component connecting the imager and photosynthesis system was constructed from aluminum alloy. Foam gaskets were positioned around the measurement area on both the leaf clamp and the chamber body to minimize gas leakage. On the underside of the leaf chamber, a circular cone-shaped latex membrane connected the chamber to the microscope lens, which faced upward to enable imaging within the chamber. Sealing tape was applied at connection points to ensure durability. The latex membrane allowed the objective lens to move along three axes inside the chamber without compromising the seal. A protrusion on the chamber body aligned with a corresponding recess on the microscope stage to secure the leaf chamber in position. In addition, the leaf clamp was firmly attached to the microscope stage with four screws after leaf sample mounting. Two tracheal connectors were positioned on each side of the measurement area and connected the internal airspace of the leaf chamber to the portable photosynthesis system via gas lines, with separate lines for inflow and outflow. A leaf chamber adapter (LI-6800-19; Li-Cor, Inc. Lincoln, NE, USA) was used to connect the gas lines to the sensor head of the photosynthesis system. An external full-spectrum light-emitting diode (LED) light source (HTY70w; Meixin, Guangdong, China) was placed approximately 30 cm above the custom-designed leaf chamber. For high-light treatments, where the light generated a significant amount of heat, an external air conditioning cooling fan was utilized to keep leaf temperature below 30°C. During the operation, the chamber temperature and relative humidity were stably maintained at 28°C and 40%, respectively.

To validate gas exchange measurements obtained from the custom-designed leaf chamber, we compared its performance against a commercial chamber using the same photosynthesis system console. The youngest fully expanded leaf from each of four maize plants was measured at the middle section. The two chambers were applied sequentially to adjacent positions on the same leaf under identical instrument settings. Measurements were performed across a light-response series, and *A* and *g*_*sw*_ were recorded after the leaf had stabilized at each light level for both chambers. As the light source differed between the two chamber configurations, data from custom-designed leaf chamber collected at fine light-intensity resolution intervals were interpolated to match the light levels used for the commercial chamber to enable a direct comparison.

### Measurement of stomatal single-cell reflectance spectroscopy with concurrent gas-exchange recording

We measured stomatal single-cell reflectance spectra and concurrently recorded gas-exchange parameters of each leaf sample using the P-HMI system. Prior to each experiment, the halogen lamp of the microscope was switched on at least 2 hours in advance for warm up and stabilize the light spectrum, as preliminary tests showed a significant increase in light intensity shortly after the lamp was turned on (*SI Appendix*, Fig. S7). For reflectance calibration, a white reference panel (Jingyi Optoelectronics Technology Co., Ltd., Guangdong, China) with the diameter of 27 mm and the reflectance of 99% across the spectral range of 250-2500 nm was imaged to cover the full measurement area of the leaf chamber. Dark current correction was performed by acquiring images with the hyperspectral imager shielded from the microscope light path. Hyperspectral images of maize stomata were then acquired with an exposure time of 60 ms over a spectral range of 400-1000 nm, with 4 nm spectral intervals and a spatial resolution of 0.11 μm/pixel. During image acquisition, the airflow from the portable photosynthesis system was temporarily disabled to prevent blurring in the image caused by vibrations resulting from air exchange between the leaf chamber and the photosynthesis system. Due to the low signal-to-noise ratio in the halogen lamp spectrum and low quantum efficiency of the image sensor below 440 nm and above 850 nm (*SI Appendix*, Fig. S7), only the 440–850 nm range with a total of 96 spectral bands was retained for further analyses. By considering variation in stomatal size and shape in different plant species, image sizes for maize, rice, and tobacco were standardized at 1632 × 545 pixels, 1632 × 364 pixels, and 1632 × 364 pixels, respectively. The total time for a single image acquisition was less than 100 s.

Regions of interest (ROIs) for each cell type were manually labeled, characterizing the bulbous ends of GCs, the central areas of SCs, and the encompassed regions of PCs, and the mean spectrum within each ROI was calculated as the representative spectrum for the corresponding cell type. Vegetation indices, including the normalized difference vegetation index (NDVI), normalized difference red-edge index (NDRE), and green normalized difference vegetation index (GNDVI), were calculated pixel-wise from the corresponding hyperspectral bands to generate index images (*SI Appendix*, Fig. S8). During preliminary validation, visual comparison showed that the spatial patterns in these index images were consistent with the extracted GC and SC ROIs, supporting the reliability of the ROI extraction procedure.

To determine an appropriate spatial sampling scheme, we used bootstrap analysis to compare confidence intervals across sampling grids ranging from 1 × 2 to 6 × 6 positions within an approximately 1 cm^2^ leaf area (*SI Appendix*, Fig. S9). Confidence intervals narrowed as the number of sampled positions increased. We therefore adopted a 2 × 2 sampling grid as a practical compromise between sampling precision and measurement throughput. Additionally, the corresponding PC spectrum was used as a local background reference and subtracted from each GC and SC spectrum to reduce out-of-focus chlorophyll interference, after which standard normal variate transformation was applied for further noise reduction and normalization. Pseudo-color red–green–blue (RGB) images were generated from hyperspectral imagery at 656 nm, 549 nm, and 444 nm.

### Experimental setup for stomatal responses to varied environmental treatments

To generate a range of stomatal opening states, maize leaf samples were subjected to seven environmental treatments, defined by combinations of three light levels and two CO_2_ concentrations, including low light with high [CO_2_] (LLHC), medium light with high [CO_2_] (MLHC), high light with high [CO_2_] (HLHC), low light with low [CO_2_] (LLLC), medium light with low [CO_2_] (MLLC), high light with low [CO_2_] (HLLC), and dark control. Light intensities for low, medium, and high light conditions were set to photosynthetic photon flux densities of 400, 760, and 1100 μmol m^-2^ s^-1^, respectively. Low and high [CO_2_] levels were maintained at 300 and 600 μmol mol^-1^, respectively. Maize plants were well watered before measurement, and leaves remained fixed in the gas-exchange chamber throughout the sequential environmental treatments. A fine grid was marked on the abaxial leaf surface to provide spatial landmarks. Under the initial treatment, the nearest unobscured stoma to each of four predefined grid intersections was selected and imaged. The grid lines did not overlap the selected stomata or their imaging regions. Following each treatment transition, gas-exchange variables were monitored until they reached an apparent stable plateau. The same grid intersections were then revisited, and the target stomata were identified by comparison with previously acquired images. The same four individual stomata were successfully relocated and imaged under all seven treatments, with no missing observations. Four biological replicates were used in all the treatments. To assess cross-species spectral responses, leaves of wheat, purslane, rice, *Arabidopsis*, and tobacco were examined under dark and HLLC conditions, with four biological replicates per species and 16 subsamples per replicate.

### PLSR modeling and validation

PLSR models were developed to predict SPA, *g*_*sw*_, and *A* from reflectance spectra. PLSR reduces data dimensionality by extracting latent variables that maximize covariance between predictors and responses, dealing with multicollinearity and offering advantages over classical regression approaches (37). Compared with principal component analysis, PLSR provides interpretability while enhancing the correlation between spectral predictors and target traits. The optimal number of latent variables for each model was determined using the mean squared error of prediction (MSEP) curve. Variable Importance in Projection (VIP) scores were calculated to assess the relative contribution of each wavelength, and bands with VIP values larger than one were considered sensitive spectral regions (38).

Model performance was evaluated using leave-one-out cross-validation (LOOCV), which is particularly suitable for small datasets as it maximizes sample utilization and reduces the influence of outliers, thereby improving model stability and accuracy (39). Coefficients of determination (R^2^), root mean square error (RMSE), and relative root mean square error (rRMSE) were calculated from the LOOCV predictions to assess model performance.

### Statistical analysis

All statistical analyses were performed using Python (version 3.10.11). ANOVA was conducted using the *statsmodels* package (version 0.14.0) to test effects of light, [CO_2_] and their interaction on the spectra of PC, GC and SC. Independent t-tests for comparing reflectance spectra were performed using the *scipy* package (version 1.14.1). PLSR modeling was implemented with the *scikit-learn* package (version 1.3.0), and Pearson correlations coefficients were calculated using the *scipy* package. Visualizations were generated with *seaborn* (version 0.13.2) and *matplotlib* (version 3.9.2). Pseudo-color RGB images were reconstructed from hyperspectral bands at 656 nm (R), 549 nm (G), 444 nm (B) using ENVI software (version 5.6).

## Data, Materials, and Software Availability

The raw stomatal hyperspectral images and vegetation-index images from Plant 1 underlying Figs. 2 and 3 have been deposited in Figshare and can be accessed via the following sharing link: https://figshare.com/s/b09ffc2f9f7b59688d85. All other data supporting the findings of this study are available within the paper and its Supplementary Information.

## Acknowledgments

This work was supported by the National Natural Science Foundation (32201650) and the International Science and Technology Cooperation Program of China (2024YFE0115000). We are grateful to State Key Laboratory of Rice Biology and Breeding (Zhejiang University) for providing rice seedlings for experiments.

## Author Contributions

H.C. and J.X. conceived the project and designed the research. Y.C. and J.X. wrote the original draft of the manuscript. Y.C. performed most of the experiments and analyzed the data. J.X. designed and developed the P-HMI system. X.Z., Yizhou Wang, Y.L., and Yin Wang contribute to scientific discussions and manuscript editing. H.C. supervised the research, acquired funding, and wrote and edited the manuscript. All authors read and approved the final manuscript.

