## Supplemental Data 1 for "In vivo Assessment of Stomatal Structure and Function Coupled with Cell Specific Hyperspectral Reflectance"

Email: jiayang.xie@syngentagroup.cn (Jiayang Xie) and hycen@zju.edu.cn (Haiyan Cen)


Supplementary Figures S1–S9

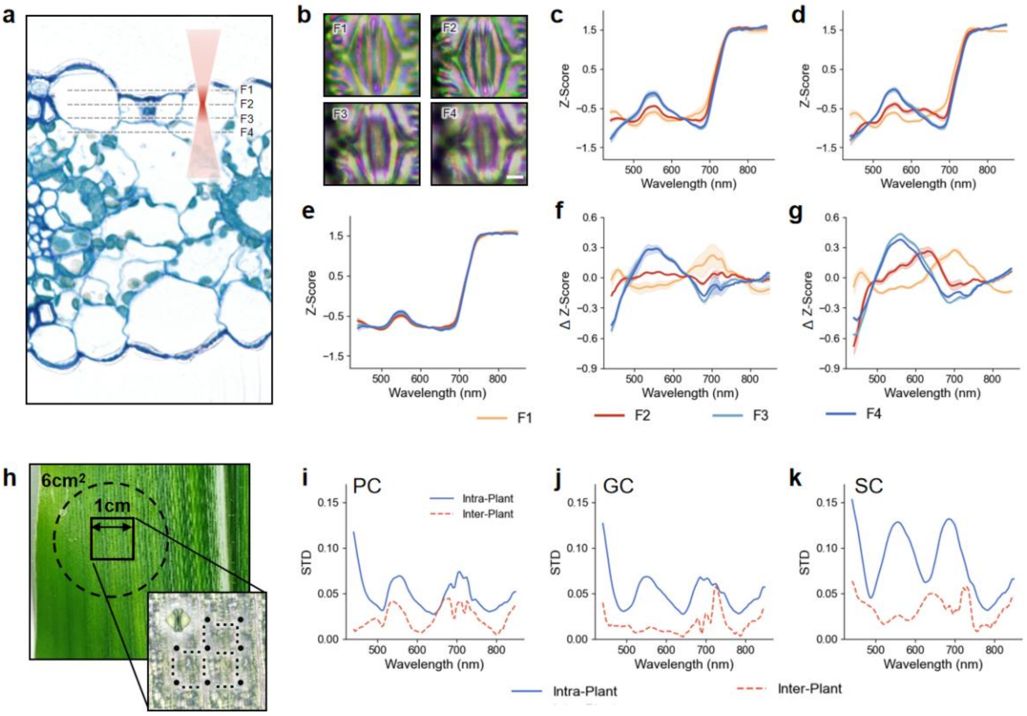


**Fig. S1. Spatial variation in stomatal spectra along vertical and horizontal axes of a leaf. a,** Focal planes along the vertical direction used for hyperspectral imaging. **b,** Representative images acquired at four focal planes (F1–F4, from top to bottom). Scale bars, 5 µm. **c-e,** Spectra extracted for guard cells (GCs), subsidiary cells (SCs), and pavement cells (PCs) at each focal plane from the same region of interest. **f, g,** GC- and SC-specific spectra obtained by subtracting the PC spectrum as background. **h,** Leaf measuring area. The dashed circle indicates the 6 $cm^2$ leaf-chamber area used for photosynthesis measurements. Stomata were sampled within an approximately 1 $cm^2$ area on the leaf surface inside the leaf-chamber area. **i-k,** The standard deviations (STD) of PCs, GCs and SCs for intra-plant and inter-plant variation. $n = 4$ biologically independent samples; data are presented as mean ± s.d.

**a**

| SPA | Df | Sum Sq | Mean Sq | F value | Pr (>F) |
|---|---|---|---|---|---|
| Light | 3 | 3229 | 1076.2 | 10.90 | <0.001*** |
| CO2 | 1 | 764 | 764.2 | 7.74 | 0.011* |
| Residuals | 23 | 2271 | 98.7 | | |

**b**

| $g_{sw}$ | Df | Sum Sq | Mean Sq | F value | Pr (>F) |
|---|---|---|---|---|---|
| Light | 3 | 0.0870 | 0.0290 | 196.90 | <0.001*** |
| CO2 | 1 | 0.0388 | 0.0388 | 263.50 | <0.001*** |
| Residuals | 23 | 0.0034 | 0.0002 | | |

**c**

| *A* | Df | Sum Sq | Mean Sq | F value | Pr (>F) |
|---|---|---|---|---|---|
| Light | 3 | 5719 | 1906.3 | 227.42 | <0.001*** |
| CO2 | 1 | 149 | 149.0 | 17.78 | <0.001*** |
| Residuals | 23 | 193 | 8.4 | | |

**Fig. S2. Analysis of variance (ANOVA) for the effects of light intensity and [$CO_2$] concentration. a,** ANOVA performed on stomatal pore area (SPA). **b,** ANOVA performed on stomatal conductance ($g_{sw}$). **c,** ANOVA performed on and net photosynthetic rate (A). The tables present degrees of freedom (Df), sum of squares (Sum Sq), mean square (Mean Sq), F-values (F), and p-values (Pr) for each factor and the residuals. n = 4 biologically independent samples; data are presented as mean ± s.d.

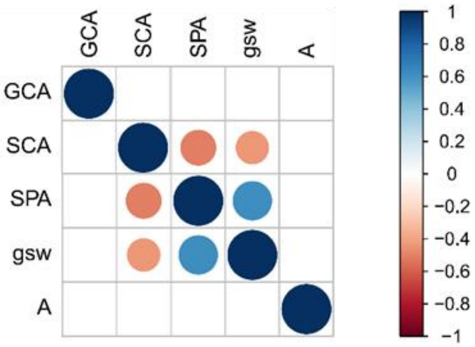


**Fig. S3. Correlation analysis among structural and functional traits.** Pairwise correlations among structural and functional traits of differences between each treatment and dark.

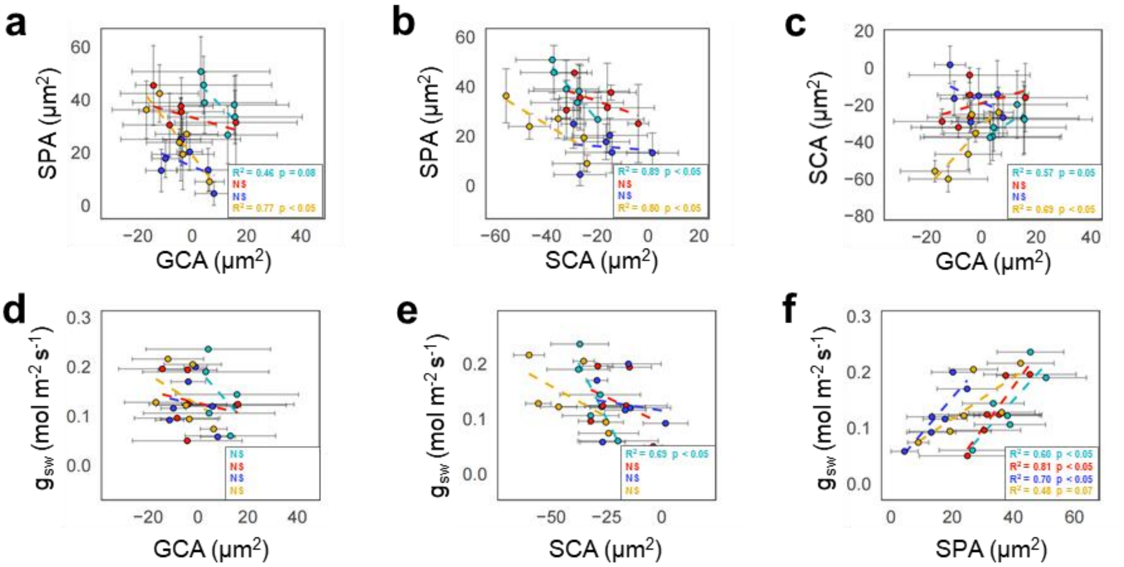


**Fig. S4. Structural and functional relationships in subsamples. a,b,c,d,e,f,** Pairwise correlations among guard cell area (GCA), subsidiary cell area (SCA), stomatal pore area (SPA) and stomatal conductance ($g_{sw}$) in subsamples. Plotted data describe 16 subsamples from four biologically independent samples with error bars showing the standard error. The colors cyan, red, green and yellow are used to represent subsamples from sample 1, sample 2, sample 3 and sample 4, respectively. The best-fit lines are shown along with the coefficient of determination ($R^2$) and associated P-value. P-values < 0.10 were considered statistically significant. NS represents No Significant Difference.

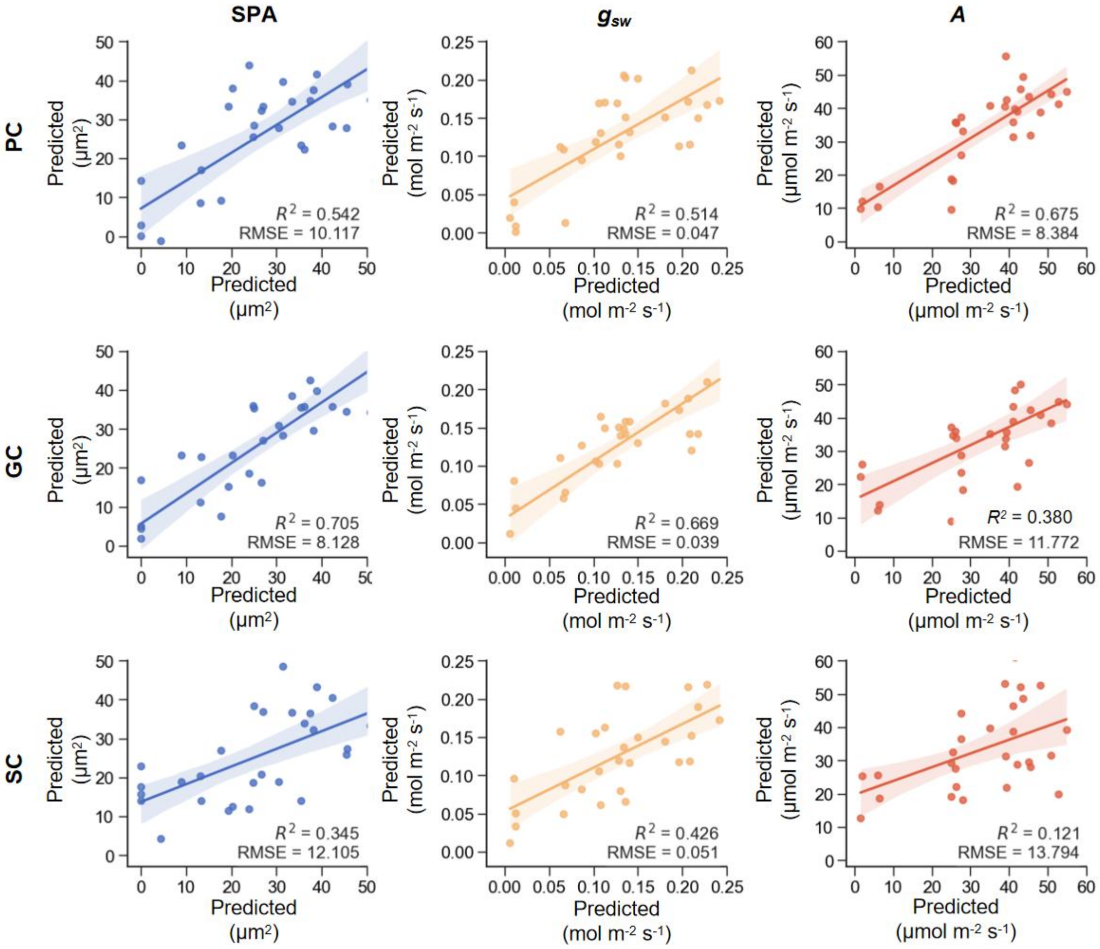


**Fig. S5. Performances of PLSR predictive models for stomatal pore area (SPA), stomatal conductance ($g_{sw}$) and net carbon assimilation ($A$), constructed with pavement cell (PC), guard cell (GC), subsidiary cell (SC) spectrum.** The best-fit lines are shown for each plot, along with coefficient of determination ($R^2$) and root mean square error (RMSE).

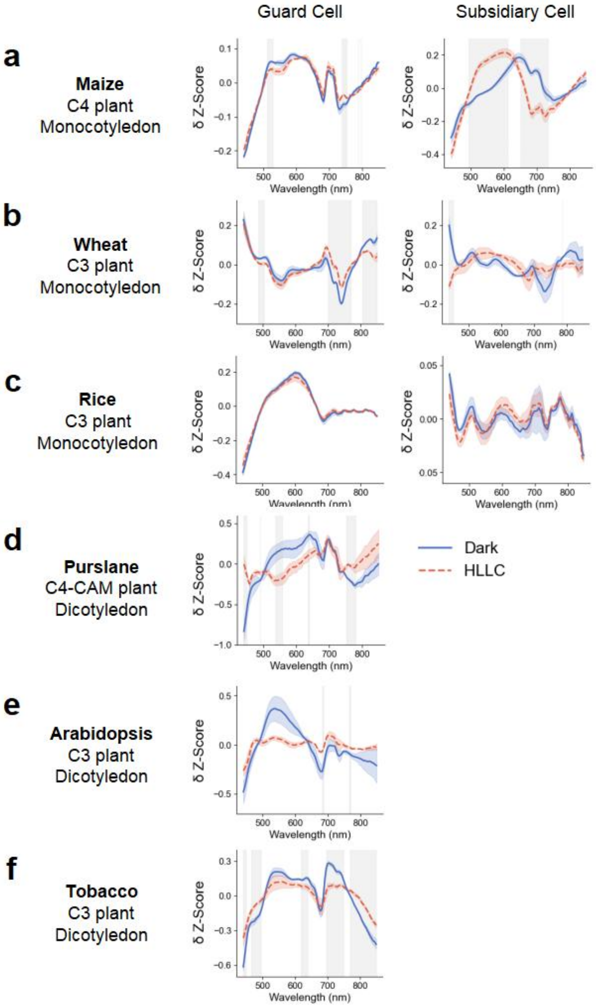


**Fig. S6. Standardized spectra across diverse plant species.** Standardized spectra captured from maize **(a)**, wheat **(b)**, rice **(c)**, purslane **(d)**, *arabidopsis* **(e)**, and tobacco **(f)** under dark and high light with low [$CO_2$] (HLLC) treatment. The solid blue and dashed red lines represent the first derivatives of standardized reflectance spectra under dark and HLLC conditions, respectively. The gray shadings indicate the spectral regions with significant differences between dark and light condition ($p<0.05$). $n = 4$ biologically independent samples; data are presented as mean ± s.e.

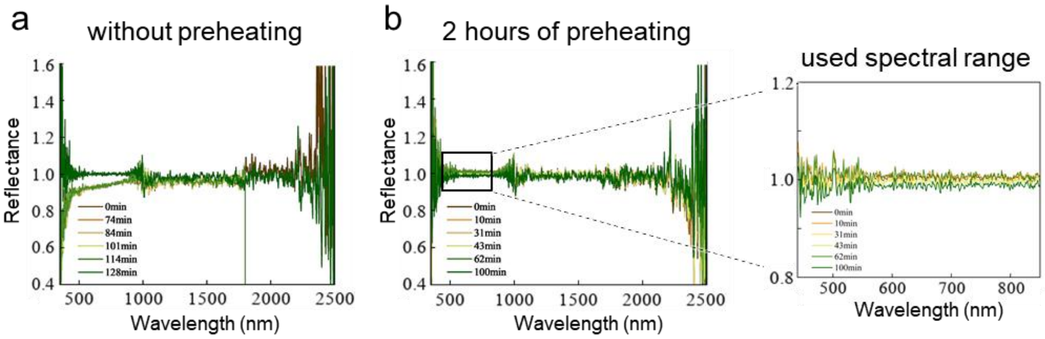



**Fig. S7. Light source stability test. a,** Reflectance of the white board under the irradiation of halogen lamp without preheating. **b,** Reflectance of the white board under the irradiation of halogen lamp after 2 hours of preheating.

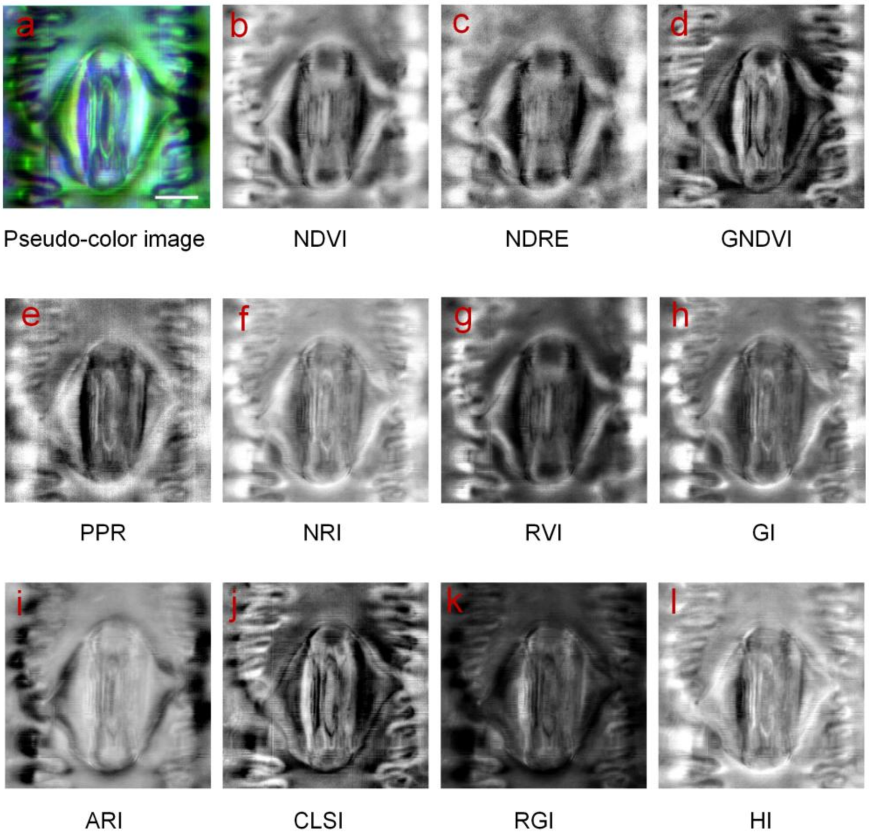


**Fig. S8. Stomatal spectral analysis based on vegetation indices.** Pseudo-color images **(a)** were reconstructed from hyperspectral bands at 656 nm (R), 549 nm (G), 444 nm (B). Vegetation indices includes **(b)** normalized difference vegetation index (NDVI), **(c)** normalized difference red edge index (NDRE), **(d)** green normalized difference vegetation index (GNDVI), **(e)** normalized ratio index (NRI), **(f)** plant pigment reflectance index (PPR), **(g)** ratio vegetation index (RVI), **(h)** greenness index (GI), **(i)** anthocyanin reflectance index (ARI), **(j)** canopy leaf structure index (CLSI), **(k)** red green index (RGI), and **(l)** hue index (HI). Scale bars, 5 µm.

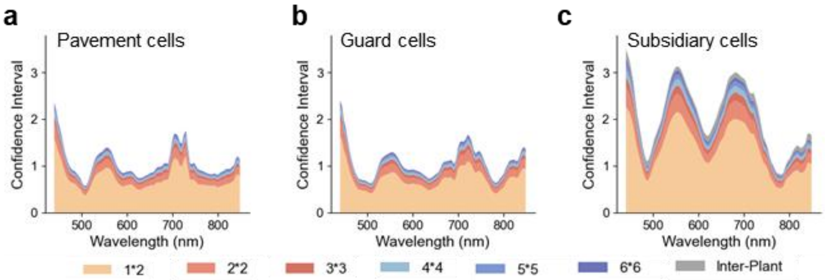


**Fig. S9. Bootstrap evaluation of stomatal sampling strategies.** Bootstrap-derived 95% confidence-interval widths for the reflectance spectra of pavement cells **(a)**, guard cells **(b)**, and subsidiary cells **(c)**, calculated using six spatial sampling grids ranging from $1 \times 2$ to $6 \times 6$ positions within an approximately 1 $cm^2$ leaf region. The confidence-interval widths were standardized across comparison groups to facilitate direct comparison. Colored profiles represent the different sampling grids, and the gray profile represents the confidence interval associated with inter-plant variation.
